# A Comparison of Image-Guided Computer-Aided Surgery Modalities for Transcondylar Screw Placement in the Canine Humeral Condyle

**DOI:** 10.64898/2026.12.24.776594

**Authors:** Joshua T. Kershaw, Matthew J. Allen

## Abstract

**Objective:** To evaluate trajectory error across five image-guided computer-aided surgery (CAS) modalities for transcondylar screw (TCS) placement in the canine humeral condyle.

**Methods:** Five modalities were compared: patient-specific guides (PSG); direct-to-image registration (DIR) CAS; point-to-image registration (PIR) with hand-held navigation (PIR-Nav); PIR with robotic-assisted execution (PIR-Robot), and PIR-Robot with a single reused registration (PIR-Robot-Rep) as a registration-isolation control. Entry point, exit point and trajectory errors were defined. Trajectory error was decomposed into registration, execution, display and procedural components. Groups were composed of 12 identical 3D printed bone models.

**Results:** No trajectory penetrated the joint at a 4.5-mm screw diameter; one PIR-Nav trajectory penetrated the cranio-proximal lateral condylar face at the 5-mm planning diameter. PSG was the most precise modality on all three primary metrics (Entry, Exit offset, Angular deviation). Registration-induced spread dominated the proximodistal axes and was attributed to a distally biased registration point cloud. Surgeon- or display-mediated variance dominated the craniocaudal axes. Robotic execution tightened the craniocaudal axes but not the proximodistal axes.

**Conclusions:** The rate-limiting engineering step for the PIR pipeline is registration along the proximodistal axis, not execution; the focus on iterative improvement needs to be on point-cloud rebalancing rather than robotic mechanism refinement. At 4.5-mm screw diameter, the choice between modalities rests on workflow and cost rather than on trajectory safety.

**Clinical importance:** Image-guided and robotic-assisted surgery are viable alternatives to PSGs for TCS placement across the canine humeral condyle.

## INTRODUCTION

Humeral intracondylar fissure (HIF) is a common cause of forelimb lameness in Springer Spaniels and French Bulldogs and predisposes to specific, complex humeral fracture patterns if left untreated ^1–3^. The principal preventative intervention is placement of a transcondylar screw (TCS) across a narrow trajectory within the humeral condyle, in a medial to lateral direction ^4–6^. The target screw size is ideally 30–50% of the condylar diameter to maximise compression across the fissure and to maintain load bearing functionality in cases of non-union ^2,7^, and the acceptable error for this trajectory has been defined as less than 1 mm and 6° deviation, with zero cases of articular penetration (safety endpoint)^4^.

Patient-specific guides (PSGs) are the current gold standard for TCS placement. Easter et al. (2020) ^8^ demonstrated their utility in clinical cases, and Kershaw et al. (2025 ^9^, 2026 ^10^) reported PSG entry position errors below 0.6 mm with zero instances of articular violation in both 3D printed humeral models and cadavers. The mean threshold for PSG accuracy established in these reports is approximately 2 mm for exit error. Despite their accuracy and precision, PSGs have potential drawbacks. Their bone footprint necessitates more extensive soft tissue dissection, potentially increasing the risk of postoperative lameness or seroma. Inadequate clearance of soft tissues can lead to poor fit and/or instability between the PSG and the underlying bone ^9,11^. These limitations have motivated a search for alternatives that allow for smaller exposures and increased precision without sacrificing accuracy or safety.

Computer-aided surgery (CAS) is well-established in human orthopedic practice and is slowly entering veterinary use ^12,13^. CAS registration pipelines fall broadly into two categories (Figure 1).

**Figure 1.**
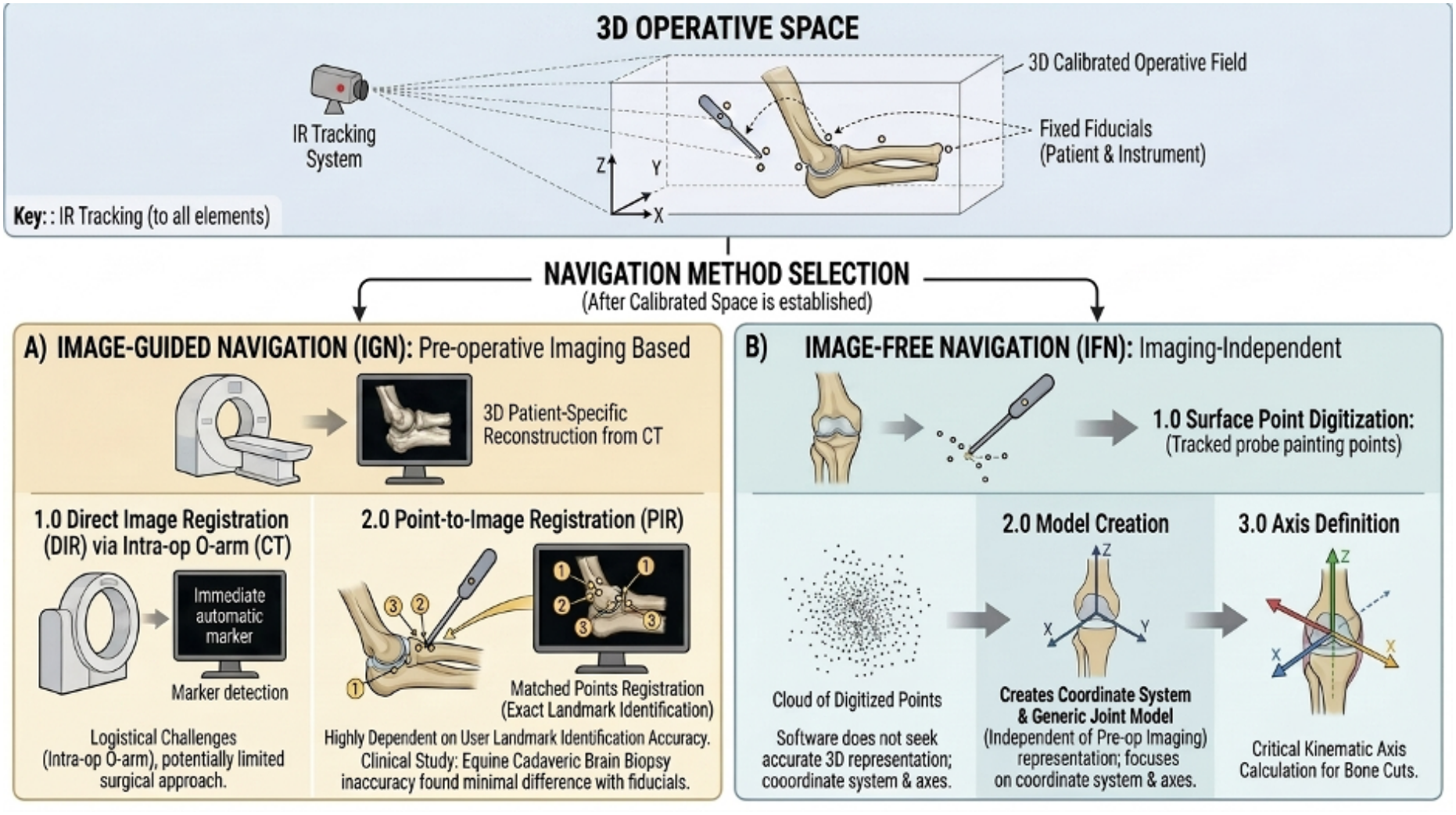
Overview of the general principles of image-free navigation (IFN) and image-guided navigation (IGN) techniques in orthopaedic surgery. Figure generated in Figurelabs.ai

Image-free navigation (IFN) navigation using intraoperative landmark digitization or intraoperative joint kinematics ^14^. And image-guided navigation (IGN), in which pre- or intra-operative images serve as a reference volume to which the patient is registered. Two forms of registration are available. Point-to-image registration (PIR) matches a preoperative computed tomography (CT) scan to the patient bone via paired or iterative-closest-point (ICP) fitting of a digitised point series^15,16^. Direct-to-image registration (DIR) derives the patient-to-image transform automatically from a fiducial tracker that is rigidly attached to the patient and captured as part of an intra-operative image.

In this study we performed a side-by-side comparison of a commercial DIR system, (DelphiVet, Imaginalis Epica) based around a commercial cone-beam CT (CBCT) based system similar to the previously described Medtronic StealthStation™ ^12,17,18^, and a PIR system (Veterinary Assistive Drill Alignment Robot, or VADAR), an open-source research platform that couples an infra-red optical tracker (Polaris Vicra, Northern Digital Instrumentation) with a collaborative robotic manipulator (Franka Research 3; Franka Robotics GmbH) ^10,19^.

The motivation for this study lies in the lack of literature comparing the technical performance, of PIR- and DIR-based navigation. Specifically, we wanted to evaluate the trajectory error across five image-guided CAS modalities for transcondylar screw (TCS) placement in the canine humeral condyle, and to understand whether the theoretical registration benefit of DIR workflows translates into clinically meaningful improvements in technical performance (accuracy and/or precision), or whether the savings in hardware and intraoperative costs make PIR a more cost-efficient option for use by veterinary surgeons. The secondary goal of this study was to quantify the technical limitations of these navigation systems and to better understand whether the primary sources of technical error are associated with operator execution or software registration.

We address these questions with a parametric analysis designed around an additive error-decomposition framework. We elected to use the arm structure to attribute observed variance to specific, addressable sources. Specifically, we compared:

- PSG group, the current benchmark for guided bone drilling
- A DIR group, in theory having zero registration error and variance, such that any errors represent freehand user execution variance
- A PIR-Nav group (ICP registration error and variance, freehand user execution variance)
- PIR-Robot (robotic assistance) group (ICP registration error and variance, robotic execution variance);
- PIR-Robot-rep (re-uses same registration) (ICP registration error, no registration variance, robotic execution variance).

We hypothesized that (1) ICP registration variance dominates in the proximodistal axes because of the density bias in the orientation of the medial point cloud on the distal humerus, and (2) surgeon-mediated execution variance will dominate in the craniocaudal axes, where the operator lacks a haptic anatomical reference across the cranially leaning slope of the medial epicondyle.

## METHODS

### Study design

This prospective study was conducted on 3D-printed plastic bone models. Five groups were defined, each consisting of twelve copies of the same humeral condyle (N = 60 total). A previous study determined the power to detect a 1 mm difference in accuracy in the humeral condyle at n = 16 ^10^, as we expected group differences below this threshold, 12 was selected as a reasonable limited number from which to draw comparison, accepting statistical power may be lacking to declare true equivalence. The first 24 specimens were randomly allocated to either DIR or PSG and then drilled in a random order within those groups. Specimens were measured sequentially and unblinded post measurement (MJA); the three PIR arms (36 specimens) were then performed as subsequent sequential studies by the same operator (JTK). The study was performed between April 2025 and January 2026, total study time was 14 days. The gap between groups is noted as a limitation of this study. Entry point, exit point and trajectory measurements were performed by the same observer (JTK) using a previously validated method ^10^.

### Error decomposition framework

Execution errors in navigated surgery are the sum of several largely independent sources:

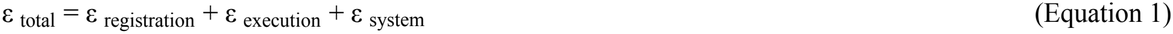

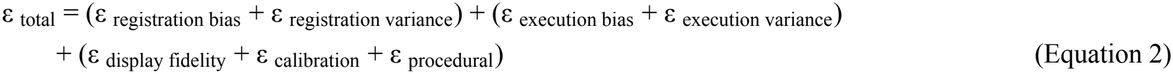

Fidelity error describes a system error where real world changes are failed to be measured by the system without lag or distortion, calibration errors are offsets in tool calibrations that carry over into execution, procedural errors are errors in other components of the system. These are grouped as ε _system_ as they are indistinguishable from each other.

Registration bias is a fixed, specimen-independent offset along a given axis, and registration variance is the specimen-to-specimen variation that can be attributed to imperfect fitting. Execution bias is the systematic drift the operator or robot adds during drilling, while execution variance is the additional spread introduced by operator or display noise.

The five-arm design that maps onto this framework, making it possible to isolate the sources of error and variance.

- PSG near zeroes registration and execution variance, leaving only calibration, procedural and design bias.
- DIR reduces registration variance to the tracker fiducial localisation error (∼0.35 mm for the Polaris optical tracking cameras) ^20,21^ but incorporates potential user error in freehand execution and display interpretability.
- PIR-Nav has additional ICP registration error ^15,16^ plus the user error similar for DIR.
- PIR-Robot shares the same registration technique as PIR-Nav, but the addition of a virtual guide restrains surgeon contribution to execution variance, however residual robotic and procedural execution variance are retained. The PIR-Nav versus PIR-Robot contrast therefore isolates surgeon/display-mediated spread.
- PIR-Robot-Rep uses a single ICP registration shared across twelve models. Hence the variance in PIR-Robot-rep is robotic variance and the difference in variance between PIR-Robot and PIR-Robot-rep is the registration induced variance.

### Models and preoperative planning

A humeral STL model from a previous study ^10^ of a mid-sized clinically normal dog between 25-40 kg, was modified to include a base mount and (where required) a fiducial tracker for the DelphiVet or VADAR system. Models for the PIR-Nav and PIR-Robot arms were printed in a wood-PLA blend on a Prusa MK3 printer with a 0.6 mm nozzle (Prusa Research, resolution 0.2 mm); PSG, DIR and PIR-Robot-rep models were supplied by a commercial 3D veterinary printing service (CABIOMEDE Vet, resolution 0.05 mm). The difference in model manufacturing and material is noted as a limitation, the increased resolution of the commercially supplied models may have improved the results in these groups.

A single model was CT-scanned (Vimego, Epica) using 0.5 mm helical slices with machine settings of 120 kV and 75 mA. DICOM data were imported into DelphiVet software. A 5-mm trajectory was placed by manually defining medial and lateral entry/exit points and was scrutinized for joint penetration in axial and 3D reconstructions. Screw diameters of 4.5 mm and 5 mm were selected as the most appropriate and the maximum acceptable, respectively, given the measurement of the minimum medullary diameter (10.2 mm, 50% = 5.1 mm). Entry and exit 3D coordinates were saved for use in PSG design, VADAR and post-operative analysis.

### Patient-specific guides (PSG)

PSGs were designed in an open-source 3D package (Blender; Blender Foundation) from a 2.5 mm planning cylinder following published guidelines ^8^. Guides were printed in autoclavable stereolithography (SLA) resin (Surgical Guide) using a Form 2 printer (FormLabs, resolution 0.05 mm) and the fit was checked on a model before use. A single PSG was used across all twelve PSG specimens; wear was monitored and deemed non-significant (Figure 2).

**Figure 2.**
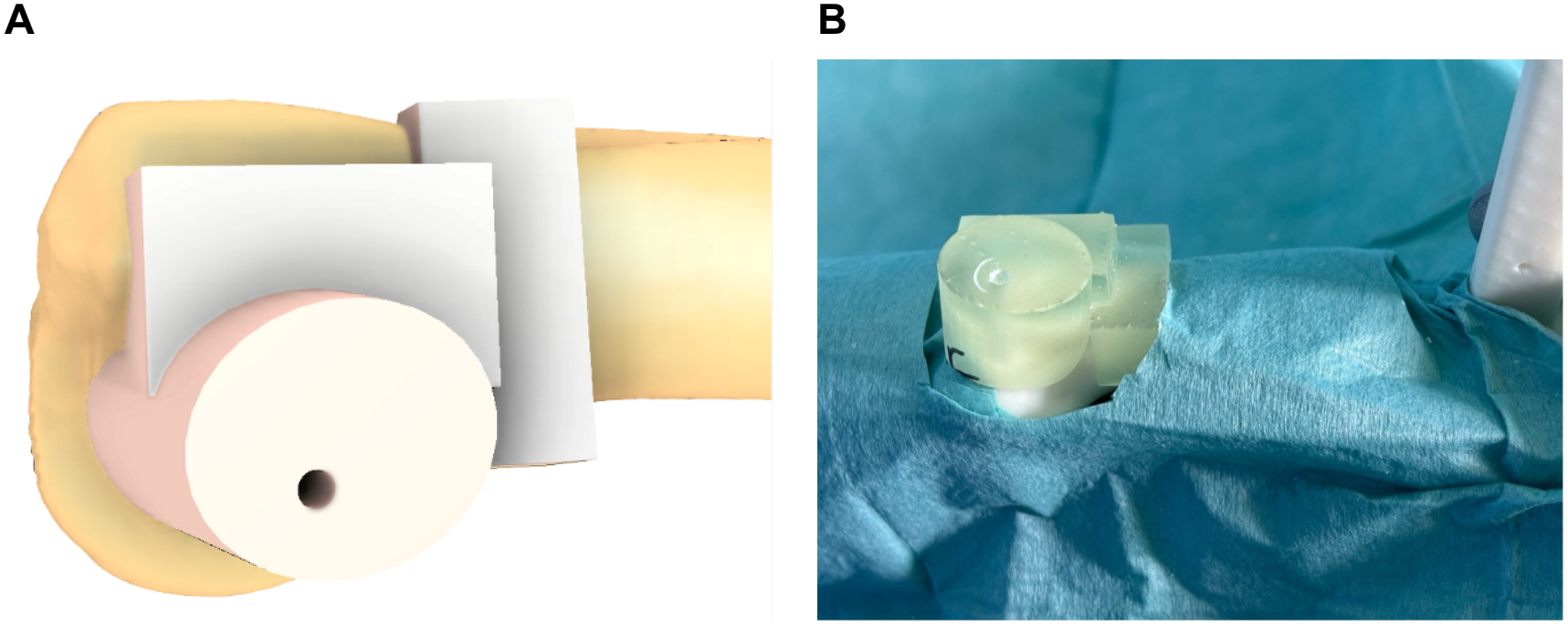
(A) Design of the PSG used in this study. 2(B) The printed guide placed in situ on the bone model; seating of the PSG necessitated an incision in the drapes of 45 mm x 30 mm.

### Intraoperative procedures

Transcondylar drill holes were drilled by a single operator (JTK) using a 2.5-mm “anti-skid” drill bit (IMEX StickTite™ ; Veterinary Instrumentation (VI)). Specimens were draped to expose only the medial epicondyle through a 45 mm x 30 mm incision for the PSG group and a 9 mm x 5 mm incision for the remaining groups. The operator recorded subjective workflow notes for each modality.

#### Direct-to-image registration (DIR)

The preoperative scan and plan were loaded, and registration referenced the fiducial tracker in the camera frame. A dimple was drilled at the planned entry point shown in the navigation overlay, the drill was aligned to the live guidance cue, and transcondylar drilling was performed (Figure 3). Registration time was prospectively recorded for the 1st 6 specimens, after which a plateau was reached, while drilling time was recorded for all 12.

**Figure 3.**
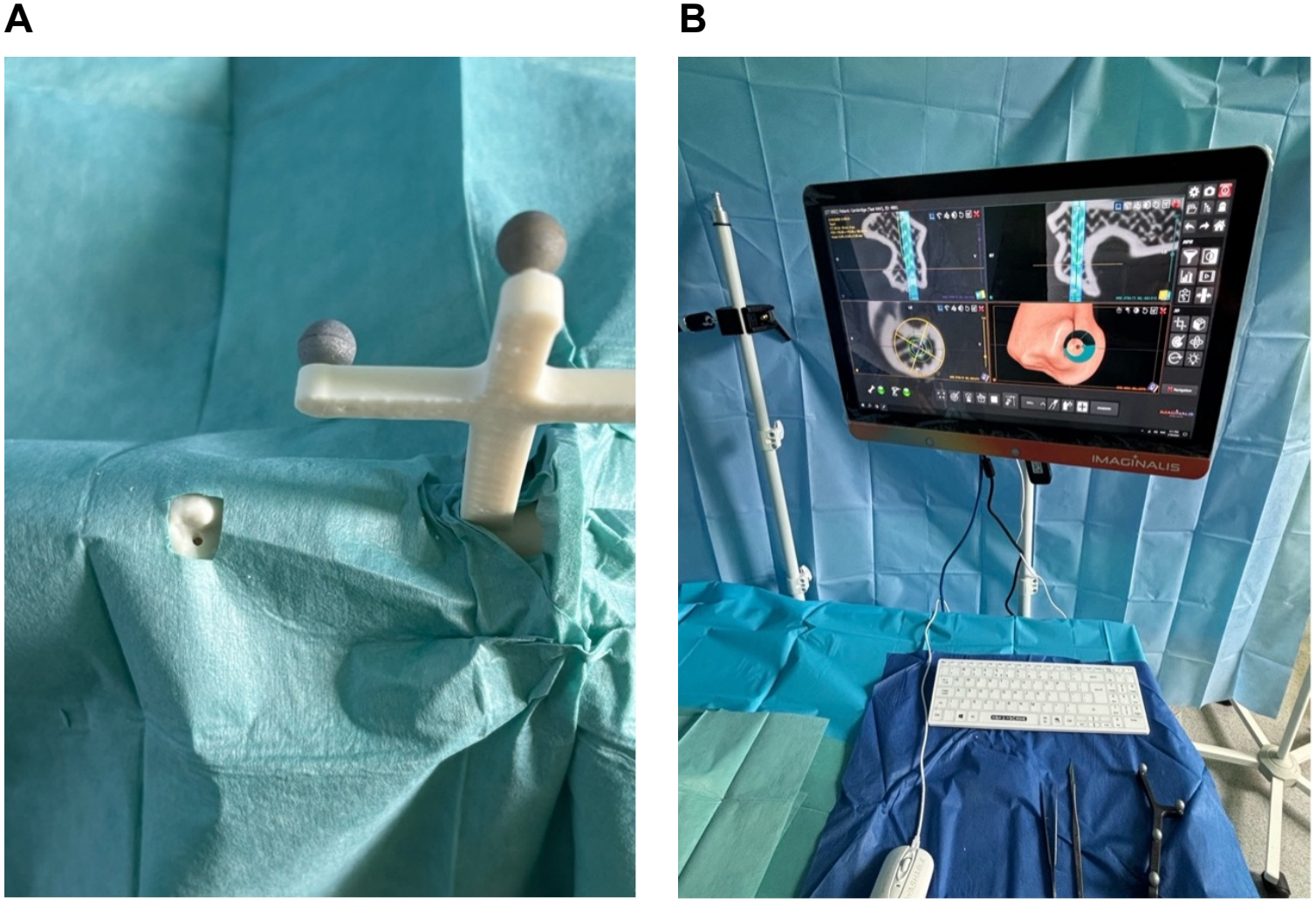
Experimental set up with the DelphiVet system. (A) The surgical drapes were incised to allow a 9 mm x 5 mm exposure of the medial epicondyle. 3(B) The graphical interface combines three orthogonal axial views with a 3D rendering to support real-time navigation of the drill trajectory (blue cylinder).

#### Point-to-image registration (PIR-Nav)

A fiducial tracker was attached to an Ellis pin (3 mm in diameter, 127 mm long; Veterinary Instrumentation) implanted in the mid-humeral diaphysis using the standard NDI attachments. The risk of tracker motion in this study was thought to be low, single operator and short operative times, and so the tracker mount was not modified. Registration combined a coarse four-point landmark match on medial landmarks with ICP ^22,23^ refinement using a medial point cloud constrained to the DIR incision. This approach was designed to remove the necessity for lateral palpation or exposure required by previous PIR workflows in the humeral condyle ^10,19^. Drilling followed the same protocol as DIR.

#### PIR-robotic assistance (PIR-Robot)

The registration procedure for PIR-Robot was identical to that used in PIR-Nav. The planned trajectory was transferred to the Franka Control Interface and the operator positioned the manipulator. Execution mode was then engaged ^19^ (Figure 4).

**Figure 4.**
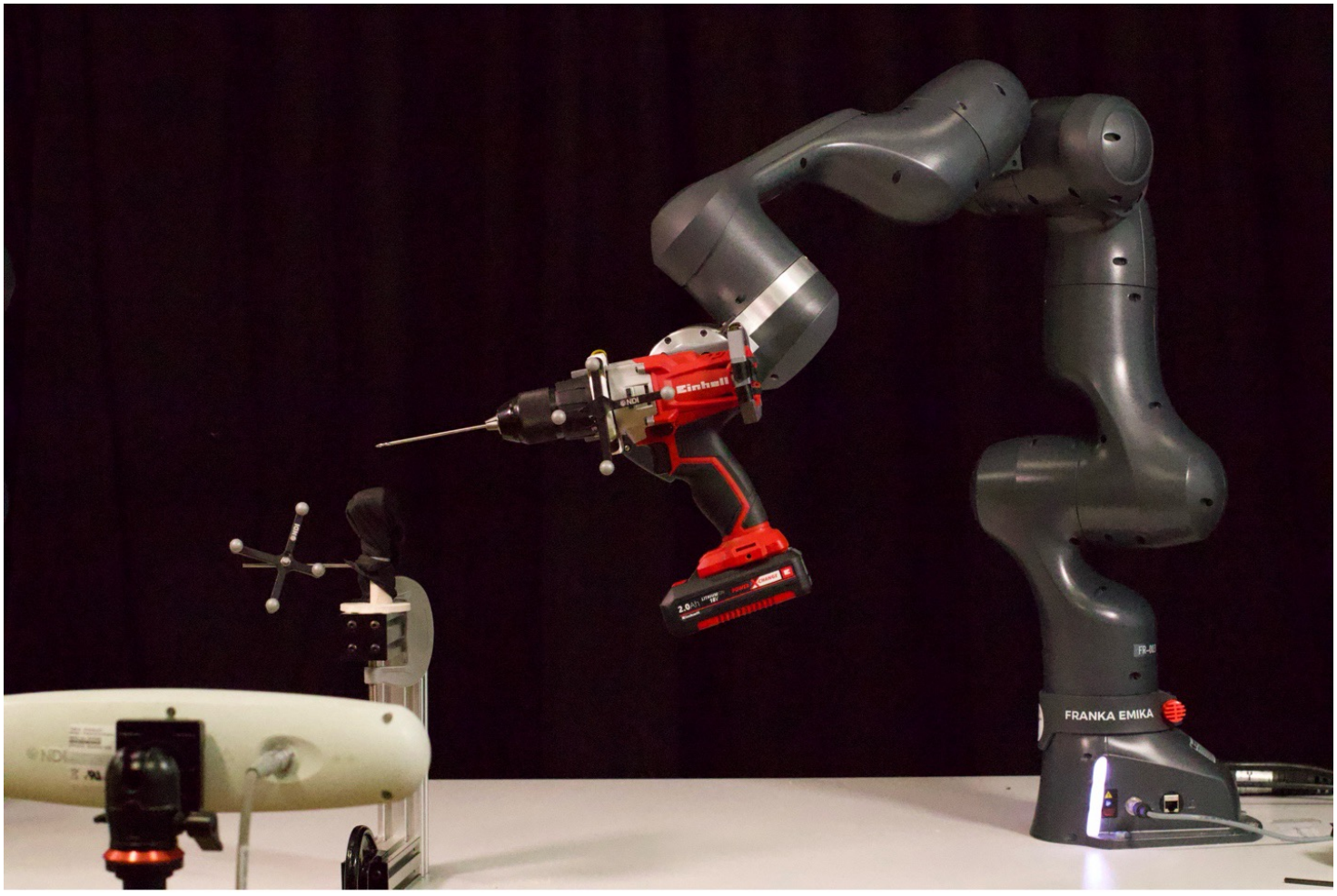
Veterinary Assistive Drill Alignment Robot (VADAR), comprising a 7-axis Franka Research 3 manipulator, an NDI Polaris Vicra infra-red optical tracking camera, and associated fiducial markers that are either rigidly attached to bone (via an Ellis pin, as in this photograph) or directly incorporated into the plastic bone model itself. This image is not indicative of the experimental set-up, it is a demonstration of the system.

Two variants of PIR-Robot were studied in this study. PIR-Robot and PIR-Robot-rep, which used a robotic execution with a single registration shared across all twelve specimens.

### Post-operative imaging and trajectory measurement

A 2.5-mm aluminium rod was inserted to mark the drill trajectory. The bone models were CT scanned (Toshiba Aquileon; 0.5 mm slices, 120 kV, 75 mA). Volumetric data were segmented in Materialise MIMICS (Materialise, v.26.0), exported to Materialise 3-Matic (Materialise, v17.0), and aligned to the preoperative model (itself aligned to the anatomical coordinate system of the humerus ^9^) via n-point and global registration. The axis for the aluminium rod was defined by the best fit of the long axis of its mesh. Nine measurements were recorded per specimen: 2D entry-point distance (mm, perpendicular to the medial lateral plane), entry cranial caudal (CC) and proximal distal (PD) components, 2D exit-point distance, exit CC and PD components, and total 3D angular deviation with CC and PD angular components. Safety was classified at both the standardised planning 5-mm ^9^ and the clinically planned 4.5-mm screw diameters by whether any part of a virtual screw penetrated the joint.

### Statistical analysis

Analyses were exploratory and conducted in Python 3.11 (scipy 1.15, pandas 2.3.3, NumPy 2.5.3) in two stages. Data are reported as mean ± standard deviations (SD), significance was set at p = 0.05, and Bonferroni correction was applied within each family of comparisons. Distributions were checked by Shapiro–Wilk and Brown–Forsythe–Levene, but rank-based tests were used throughout. Primary metrics and drilling time were compared across groups by Kruskal–Wallis with pairwise Mann–Whitney U (Bonferroni ×10; rank-biserial effect size (r_rb_)), signed components against zero by one-sample Wilcoxon, and drilling order against each primary metric within groups by Spearman rank correlation. Group location and precision (Figure 6) were summarised by the centroid of the signed 2D errors and by radial RMSE, the root-mean-square distance of specimens from their own centroid. Multivariate dispersion is the effective SD, det(Σ)^1/(2k), from each group’s covariance matrix. The registration sub-study localised eight targets in 15 repeat registrations per system. Each target yielded a localisation error and repeatability (σ). Systems were compared by paired t-test on the six per-target errors by paired t-test on log σ ratios, and, at individual targets, by two-sided F test on the variance ratio. All 95% confidence intervals are two-sided.

**Figure 5.**
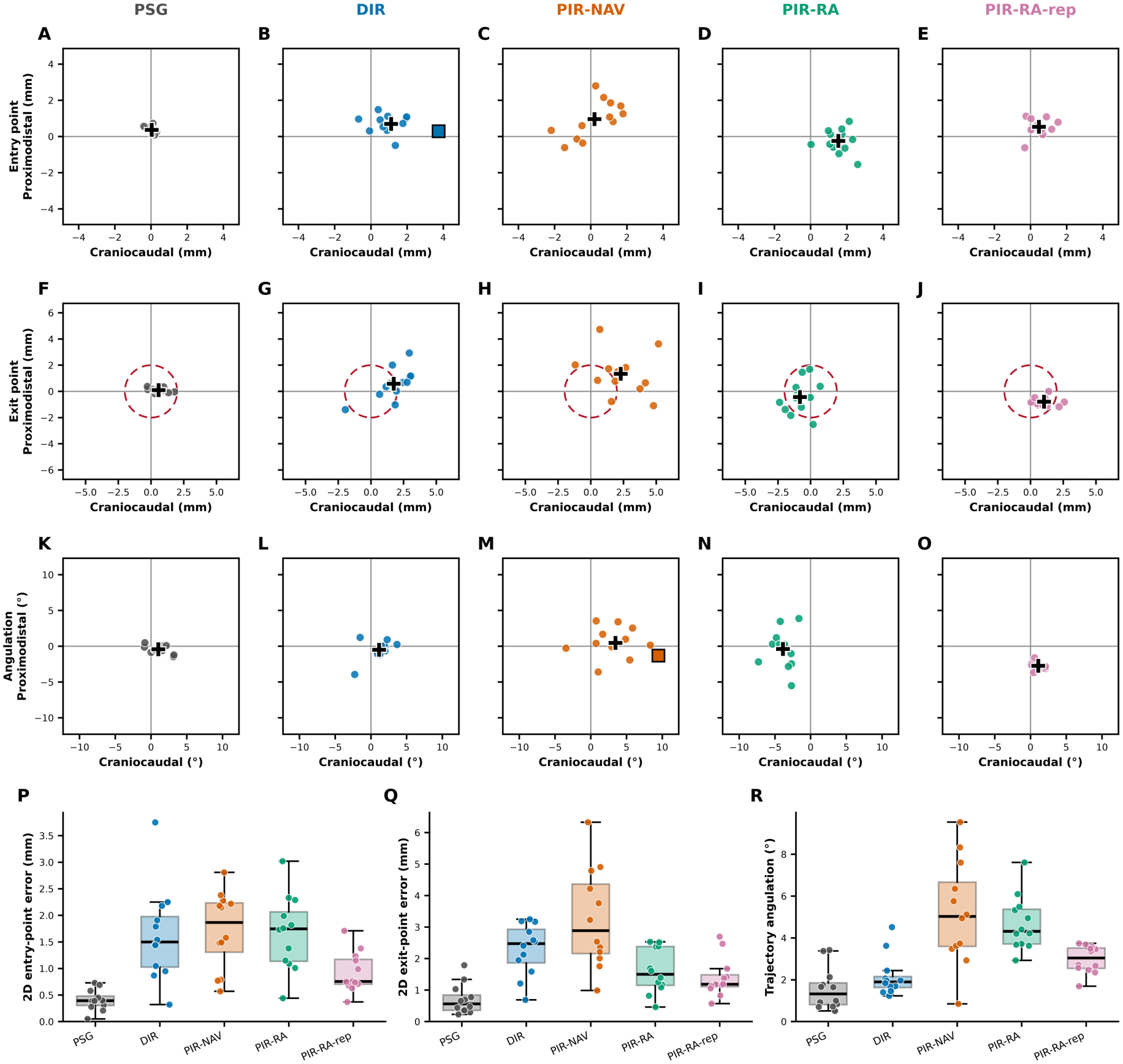
Polar (A-O) and box plots (P-R) showing the distribution and magnitude of errors in 2D entry- and exit-points (in mm) and in 3D drill hole trajectory (in degrees). Groups are Patient-Specific Guide (PSG, grey), Direct to image registration (DIR, blue) with handheld navigation, Point to image registration (PIR) with handheld navigation (Nav, orange), a Robotic-Assisted mechanism (Robot, green), or the use of a Robotic-Assisted mechanism with a single registration (Robot-rep, pink). A-O, + is the group mean and squares are identified outliers. In F-J the red circle represents the 2 mm defined window for the accuracy of PSG exit location in Canine Cadavers (Kershaw et al 2025 ^9^). In P-R the black line is the group median, the box represents the inter-quartile range (3^rd^ to 1^st^ quarter), whiskers represent 1.5x the interquartile range.

**Figure 6.**
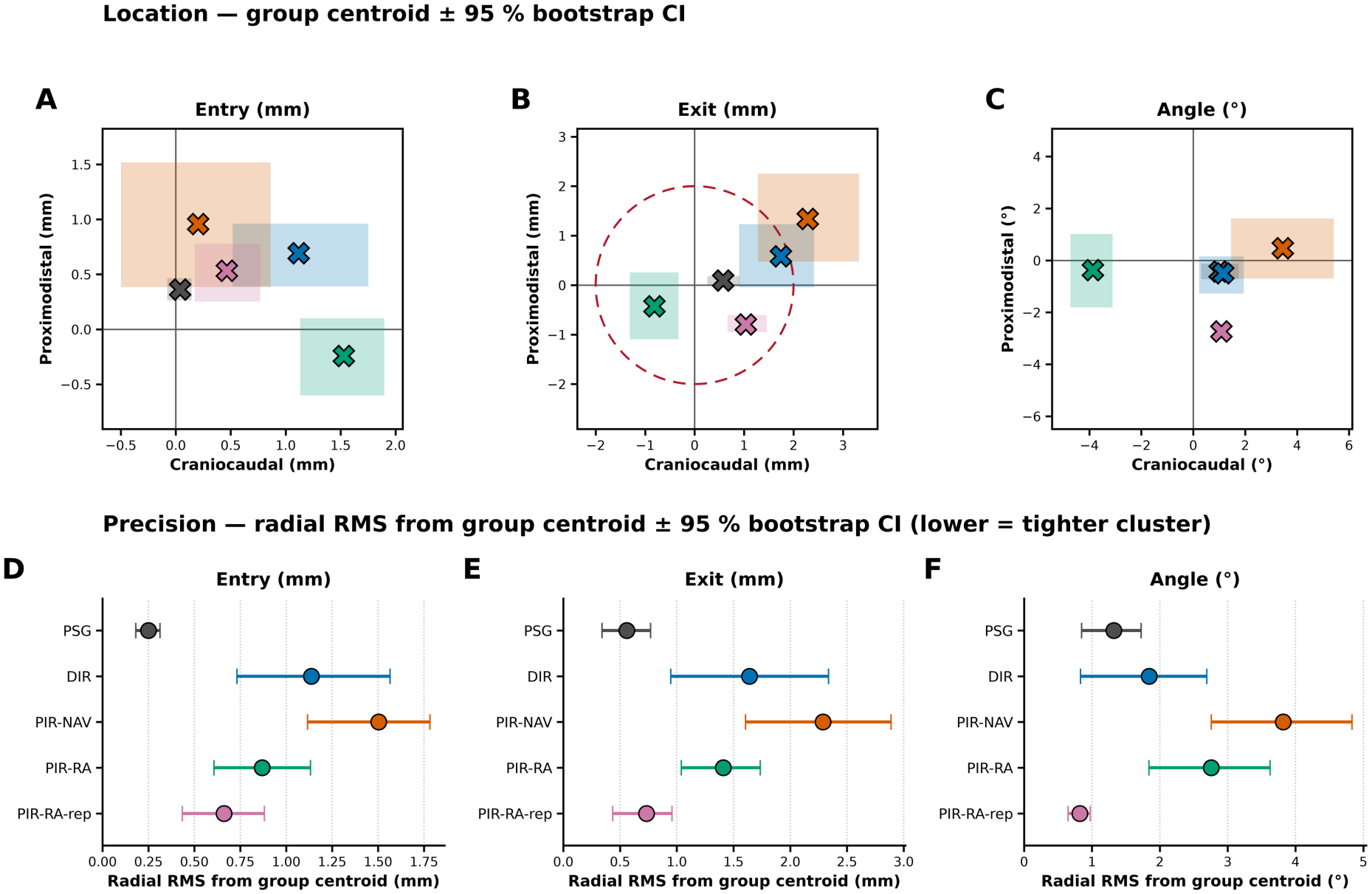
Between-group differences in entry, exit and trajectory location and precision. (A-C) Group centroid of the 2D signed error for each location (mean × markers) with 95 % bootstrap confidence intervals (shaded rectangles, N = 12 per group). Sign convention: + cranial / + proximal; − caudal / − distal. The dashed red circle on the Exit panel marks the 2 mm cadaveric exit safety radius^9^. Non-overlapping CI rectangles indicate centroids that differ between groups. (D-F) Radial RMSE distance from each group’s own centroid (filled circles) with 95 % bootstrap confidence intervals (whiskers), a 2D precision metric in the same units as panel A-C; lower values denote a tighter cluster. Non-overlapping CI bars indicate precisions that differ between groups. Pre-specified pairwise contrasts (PSG vs PIR-Nav, DIR vs PIR-Nav, PIR-Nav vs PIR-Robot, PIR-Robot vs PIR-Robot-rep) were tested by 10,000-permutation tests on the Euclidean centroid distance (location) and on the log-ratio of radial RMSE (precision), Bonferroni-corrected ×4 within each location-metric block. Group labels and colors as for Figure 5. 2.91°, p < 0.001). The same configuration is also the most centroid-offset as registration variance dominates total variance.

## RESULTS

### Safety

All drilled specimens were considered safe against the optimal screw for this bone model (4.5-mm). When the screw diameter was increased to 5 mm, 59 of 60 trajectories (98%) were classified as safe. The unsafe trajectory was PIR-Nav specimen 3, in which the drill hole penetrated the cranial aspect of the capitulum.

### Aggregate trajectory metrics

Primary trajectory metrics are summarized in **Table 1** and **Figure 5**. PSG was the most precise modality on all three metrics (entry 0.41 ± 0.19 mm, exit 0.70 ± 0.47 mm, trajectory 1.56 ± 1.00°). PSG was significantly different from all other groups on entry and exit distance and from all except DIR on angle. DIR and PIR-Nav entry and exit point errors were not statistically different, but DIR had significantly higher reproducibility in angular trajectory than PIR-Nav (p = 0.022 after Bonferroni correction, rank-biserial r = 0.74). PIR-Robot-rep was significantly tighter than PIR-Robot on exit distance and angle.

**Table 1.** Primary positional and trajectory angulation errors by group, Patient-Specific Guide (PSG), Direct to image registration (DIR) with handheld navigation, Point to image registration (PIR) with handheld navigation (Nav), a Robotic-Assisted mechanism (Robot), or the use of a Robotic-Assisted mechanism with a single registration (Robot-rep). Data represent mean ± SD for N = 12 specimens per group. Entry- and exit-point errors are 2D positional measurements made in the sagittal plane; trajectory angulation is a composite angular measurement defined in the full 3D space.

| **Group** | **Entry 2D (mm) Mean ± SD** | **Exit 2D (mm) Mean ± SD** | **Trajectory (°) Mean ± SD** |
|---|---|---|---|
| PSG | 0.41 ± 0.19 | 0.70 ± 0.47 | 1.56 ± 1.00 |
| DIR | 1.63 ± 0.88 | 2.30 ± 0.82 | 2.16 ± 0.97 |
| PIR-Nav | 1.72 ± 0.73 | 3.26 ± 1.57 | 5.19 ± 2.48 |
| PIR-Robot | 1.67 ± 0.70 | 1.61 ± 0.71 | 4.69 ± 1.29 |
| PIR-Robot-rep | 0.92 ± 0.38 | 1.40 ± 0.62 | 2.98 ± 0.66 |

### Variance decomposition

**Table 2** reports the two key variance-ratio contrasts grouped by anatomical axis. Registration-induced spread (PIR-Robot vs PIR-Robot-rep) dominated the proximodistal axis. Surgeon mediated execution variance, predominated in the craniocaudal axis.

**Table 2.** Variance-ratio contrasts by axis, groups as defined in Table 1. Ratios greater than 1.0 reflect increase variance in the numerator relative to the denominator. CC = craniocaudal; PD = proximodistal.

| **Component** | **Surgeon mediated variance**<br>**SD<sub>PIR-Nav</sub> / SD<sub>PIR-Robot</sub>** | **Registration variance**<br>**SD<sub>PIR-Robot</sub> / SD<sub>PIR-Robot-rep</sub>** |
|---|---|---|
| **Craniocaudal** |  |  |
| Entry CC (mm) | 1.81 | 1.27 |
| Exit CC (mm) | 2.10 | 1.23 |
| Angle CC (°) | 2.40 | 2.14 |
| **Proximodistal** |  |  |
| Entry PD (mm) | 1.61 | 1.37 |
| Exit PD (mm) | 1.32 | 3.78 |
| Angle PD (°) | 0.81 | 4.68 |

Registration-induced spread (PIR-Robot vs PIR-Robot-rep) dominated the proximodistal axis. Surgeon mediated execution variance, predominated in the craniocaudal axis.

### Group differences in location and precision

Between-group differences in the 2D entry, exit and trajectory error components are shown in **Figure 6**.

The centroids for PIR-Nav and PIR-Robot differed significantly at all three locations, with differences in centroid location of 1.79 mm for entry point, 3.57 mm for exit point, and 7.36° for trajectory (all p < 0.001). These data confirm the opposite-sign pattern between human and robotic execution as a between-group effect rather than only an offset from zero.

The results seen with PIR-Robot-rep were also significantly different from those seen with PIR-Robot, with deltas in centroid location of 1.32 mm for entry point, 1.88 mm for exit point, and 5.48° for trajectory (all p < 0.001). The 5.48° angular gap between PIR-Robot and PIR-Robot-rep quantifies the registration-derived component of the angular error.

By contrast, DIR and PIR-Nav centroids did not differ at any location, and their radial RMSE values were statistically indistinguishable.

Most of the differences between PSG and image-guided execution lay in repeatability rather than the accuracy of centroid position; positioning and angulation were more tightly constrained with PSG than with PIR-Nav at every location - radial RMSE 0.26 vs 1.58 mm at entry, 0.60 vs 2.42 mm at exit, and 1.40° vs 4.02° in trajectory (all p < 0.001). Outcomes in the PIR-Robot-rep group were significantly more repeatable than in the PIR-Robot group for exit point location (radial RMS 0.78 vs 1.48 mm; p = 0.008) and drill hole trajectory angulation (0.86° vs

### Multivariate dispersion

Trajectory dispersion data are shown in **Table 3**.

**Table 3.** Trajectory dispersion split by translational and angular errors, groups as defined in Table 1. Per-axis SD = det Σ^1/(2k)^ in mm or °; 95% confidence intervals (CI) are 5,000-sample bootstrap percentile intervals. log det Σ shown for reference. Translational comprises entry CC, entry PD, exit CC, exit PD; Angular comprises angle CC, angle PD. Lower values indicate tighter dispersion. Groups are ordered by translational effective SD.

| **Group** | **Trans. eff SD (mm) [95% CI]** | **log det Σ<sub>T</sub>** | **Ang. eff SD (°) [95% CI]** | **log det Σ<sub>A</sub>** |
|---|---|---|---|---|
| PSG | 0.19 [0.10, 0.20] | −13.40 | 0.78 [0.49, 0.88] | −1.00 |
| PIR-Robot-rep | 0.40 [0.20, 0.42] | −7.43 | 0.62 [0.40, 0.70] | −1.94 |
| PIR-Robot | 0.71 [0.38, 0.76] | −2.79 | 1.99 [1.05, 2.39] | 2.76 |
| DIR | 0.71 [0.31, 0.77] | −2.72 | 1.37 [0.46, 1.77] | 1.25 |
| PIR-Nav | 1.14 [0.65, 1.16] | 1.08 | 2.78 [1.81, 3.13] | 4.09 |

Splitting the metric makes explicit that PIR-Robot matched DIR in translational precision but underperformed it in angular precision, consistent with the ICP registration-derived rotational bias identified in the previous section.

### Procedural times and operator-recorded events

Drilling time differed across modalities (Kruskal-Wallis H = 32.4, p < 0.001). Robotic execution (PIR-Robot, 18.4 ± 9.2 s) was similar to that for the patient-specific guide (PSG, 17.6 ± 2.6 s; Bonferroni-corrected p > 0.99) and approximately four times faster than human-driven image-guided drilling (PIR-Nav, 105.5 ± 37.5 s; p = 0.003) or DIR drilling (71.5 ± 25.7 s; p = 0.004). Registration time did not differ significantly between DIR and PIR-Nav (Mann-Whitney p = 0.95), although DIR registration was substantially more variable (SD 92 s vs 9 s) and ranged from 85 to 310 s in the six recorded specimens. This may have been due to the fact the authors had limited training with the DIR system, although no learning curve in registration time was observed.

One intraoperative complication was documented in the DIR group, drill tip slip; the affected specimen was retained for analysis (entry error 3.75 mm versus group median 1.50 mm). A learning effect previously unreported for PSG was seen in this study. A strong negative Spearman correlation between drilling sequence and all three primary metrics was present in the (entry ρ = −0.70, p = 0.012; exit ρ = −0.58, p = 0.048; angle ρ = −0.69, p = 0.013), however no order effect was observed in the other groups (|ρ| ≤ 0.20, all p ≥ 0.53).

### Registration error

Mean root mean square error (RMSE) for PIR registration was 0.23 mm (range 0.19–0.26 mm). To assess registration accuracy and repeatability between DIR and PIR, we measured the offset from known points (N=8) spread across the model to those points in 15 separate PIR and DIR registrations. Two points (T1 and 2 representing the planned entry and exit points) were discarded due to high placement errors as these did not have a marked dimple visible in the CT scan and on the physical model. ICP based registration localised to a mean error of 2.59 ± 1.71 mm with a repeatability of σ = 2.12 ± 1.22 mm, Intra-operative image registration localised to a mean error of 3.30 ± 1.27 mm with a repeatability of σ = 0.52 ± 0.07 mm, and the planned axis was reproduced to 2.73 ± 1.15° by PIR and 2.57 ± 0.96° by DIR. PIR was significantly more accurate than DIR across the six printed dimple targets (mean paired difference 0.71 mm, 95% CI 0.39–1.04; paired t, p = 0.0024) but significantly less repeatable (geometric mean σ ratio 3.5×, p = 0.011). That repeatability penalty was confined to the peripheral fixture targets, i.e. the furthest points from the ICP point cloud, placed on the fiducial tracking object. At the two targets flanking the transcondylar axis PIR’s run-to-run scatter was indistinguishable from DIR’s (F test, p = 0.37 and 0.24), and the two methods did not differ in axis repeatability (2.73 ± 1.15° vs 2.57 ± 0.96°, p = 0.49). Localisation of points is shown in Figure 7 without T1 and T2.

**Figure 7.**
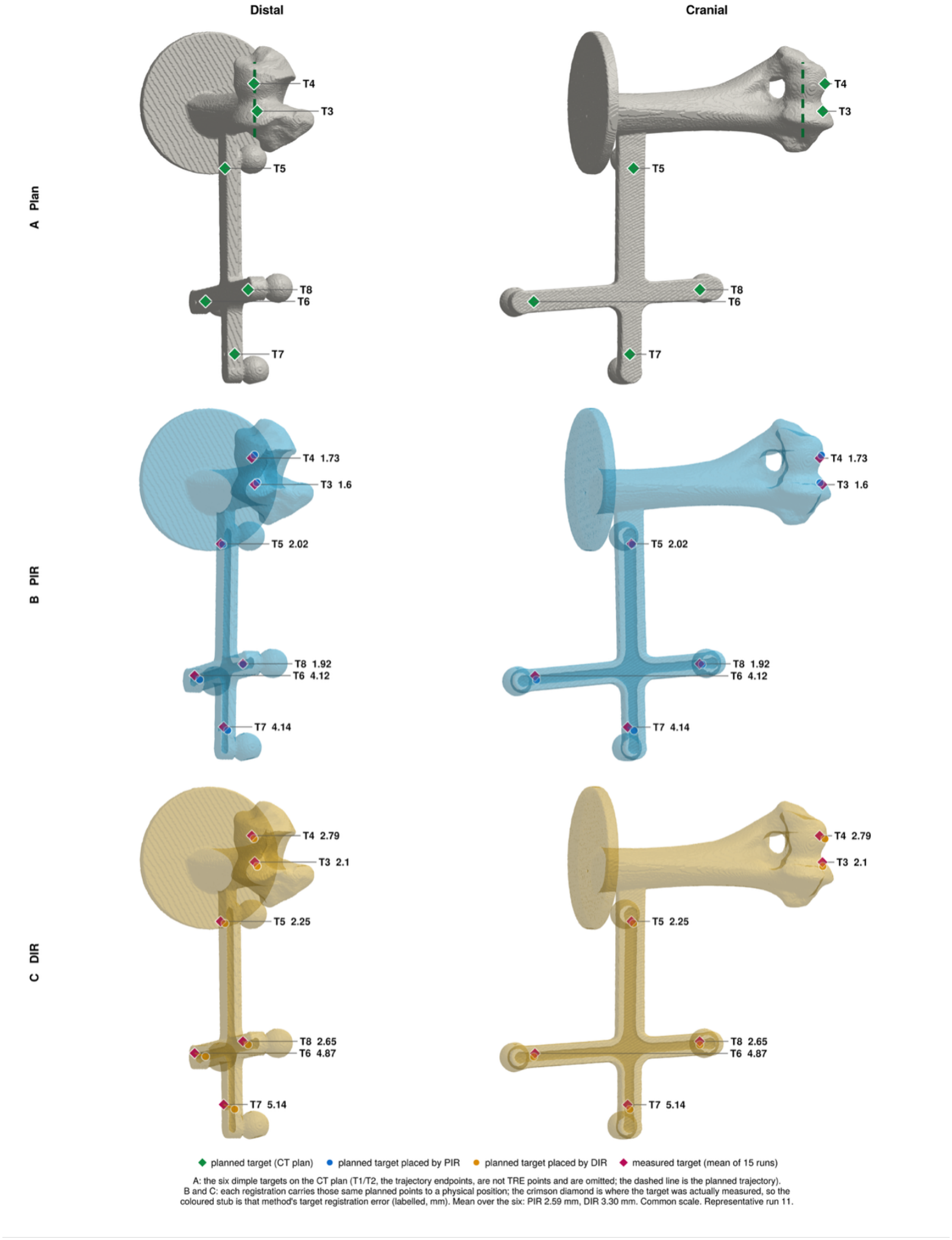
(A) Registration points T3-T8 plotted against A, the planning bone in the CT frame, (B) Mean distance errors for bone models registered by PIR and (C) DIR, with the associated distance error in mm to each point from the recorded point.

## DISCUSSION

In this study there was no difference in safety (i.e. risk of joint penetration) between models drilled using PSG, DIR, PIR-Nav or PIR with robotic assistance. We failed to replicate the parity of exit position error that robotic assistance has previously shown to PSG ^10^. This may be because our PSG group numerically outperformed previously published PSG data in the humeral condyle ^8,9^, potentially due to an enlarged guide footprint that may not be clinically realistic, improved print resolution, the lack of soft tissue interference, or that our study was underpowered to evaluate statistical comparisons without significant type II error. Despite this limitation we believe our study provides valuable information for surgeons who may wish to use navigation-based techniques in their practice.

In this study there are three different registration pipelines to consider. The error within PSG ‘registration” is determined by the accuracy of model reconstruction and 3D printing. This can be deemed to be negligible as the SLA printer used has a resolution of 0.05 mm and there are no overlying soft tissues to distort the surface. A limitation of this assumption is that the guide bone offset was not measured on the post-operative CT scans. This should become common practice for future studies involving pre-clinical use of PSG, as it allows for a better understanding of the exact mechanism of guide failure, i.e. whether excessive motion or poor fit was due to poor guide design and incorrect seating, or technical failure in bone preparation (exposure and soft tissue clearance).

The registration error associated with DIR navigation reflects the fiducial localization error of the IR camera (0.35 mm) and the software’s accuracy in correctly computing the CT to bone tracker frame transform.

PIR navigation has a known registration error. Previous studies in human orthopaedics have shown no difference in PIR and DIR based execution errors ^24^, and others have quantified the margin of PIR based navigation error at approximately 1 mm ^25^. In this study we found that PIR navigation resulted in statistically improved overall registration accuracy, but no difference in drill axis error relative to DIR. This offers support for the feasibility of using point-based navigation over more expensive image derived registration techniques.

The PIR registration error is a combination of the initial calibration error in the pointer object (RMSE = 0.3-0.5 mm), residual error in the ICP based algorithm (RMSE = 0.29mm), and an error that comes from point cloud distribution. Previous work has outlined how ICP algorithms can cause a rotation based on the relative density of the plotted point cloud. In our study we used a limited exposure on the medial epicondyle, leaving a large lever arm effect in both the mediolateral and the proximodistal axis.

Despite near perfect registration PSGs have a number of established practical limitations, including instability on the bone surface, soft tissue interposition ^10^, and the need for a more extensive surgical exposure. A more recently documented challenge with the use of PSGs in canine total knee replacement lies in the risk of inadvertent damage to the collateral ligaments ^26^. None of these limitations are reflected in an isolated plastic bone model, so the near-zero error associated with PSGs in the current study represents idealised rather than achievable accuracy, This is why in earlier figures (Figures 5, 6) a 2mm exit barrier was outlined as the gold standard for TCS placement. In this study PSG screw trajectory angulation was again limited to the cranial caudal axis suggesting long axis rotational instability was still the main determiner of PSG inaccuracy in the humeral condyle.

DIR can be well replicated in these model case studies as soft tissue anatomy has no effect of registration or execution. The bone models were also covered to obscure the operator from the medial lateral axis and so the only visual input available was the DIR navigation software. DIR navigation was best able to replicate the PSG TCS angulation (2.16 vs 1.56°), but it suffered from a near equal entry step error to the PIR-Nav group (1.63mm ± 0.88 vs 1.72mm ± 0.73). This suggests surgeon error and cranial drill bit slip may be the key determinants of entry position location and error. In our study the effect of this may be exaggerated by the fact the surgeries were conducted by a non-specialist surgeon; more experienced surgeons may deal with this problem more effectively, and this needs to be evaluated in future work.

Overall, PIR-Nav resulted in worse trajectories, i.e. increased angulation to the plane of a fissure, than the DIR Nav models, due to an increased screw angulation compared to the plan focused mainly in the cranial direction. In the results section we decomposed this into a surgeon mediated error with the use of the PIR system. This was because when the surgeon was assisted by the robotic mechanism, the cranial caudal variance was greatly reduced, and we saw no difference in registered angular trajectory error between DIR and PIR. One noted issue with the use of the VADAR-Nav software was the dual head up display workflow. This allows the surgeon to live see drill axis tip position and angulation as two target plots. However, potential overfocusing on an inaccurate angulation at the expense of entry position may have predisposed to poor overall trajectory. This is in comparison to the commercial DIR software, where a live axial CT aiming screen is used, which the authors found much more interpretable and easier to use. It is also possible that differences between the point clouds in the robotic and handheld nav groups predisposed to different error directions. This is made more likely by the fact the PIR-Robot-rep group shares a statistically different localization to the PIR-Robot group rather than simply lying within this larger group.

The use of robotic execution was associated with reduced variance in outcome (entry and exit precision), a reduced absolute error compared to handheld navigation (both PIR and DIR exit position), and a faster drilling time that was comparable to a physical guide. The use of a repeated registration group made it possible to evaluate the effect of pure variance in robot-surgeon interface execution. This interface involves the error in tracker localization for impedance control, robot positioning error, and surgeon mediated pull on the robot end effector. The variance within this group was equivalent to that of a physical guide, suggesting that future improvements in robotic execution lie not in the robot-surgeon interface but in the patient registration step of the procedure. Figure 8 demonstrates this as by measuring the execution in the VADAR software by recording the end drill position we can see the system reported a random sub-1 degree error. However, in our CT based analysis, we see a systematic caudal angulation and a random proximal distal angulation. This suggests independent of surgeon execution, there is a pure bone long axis rotation caused by the ICP registration algorithm. This systematic registration error, combined with a low random execution error, as demonstrated by our single registration execution, suggests that registration should be the major engineering focus for future PIR workflows, especially considering ICP point balancing to prevent density pull of the bone mesh driven by the algorithmic weighting for low RMSE at these tightly clustered points.

**Figure 8.**
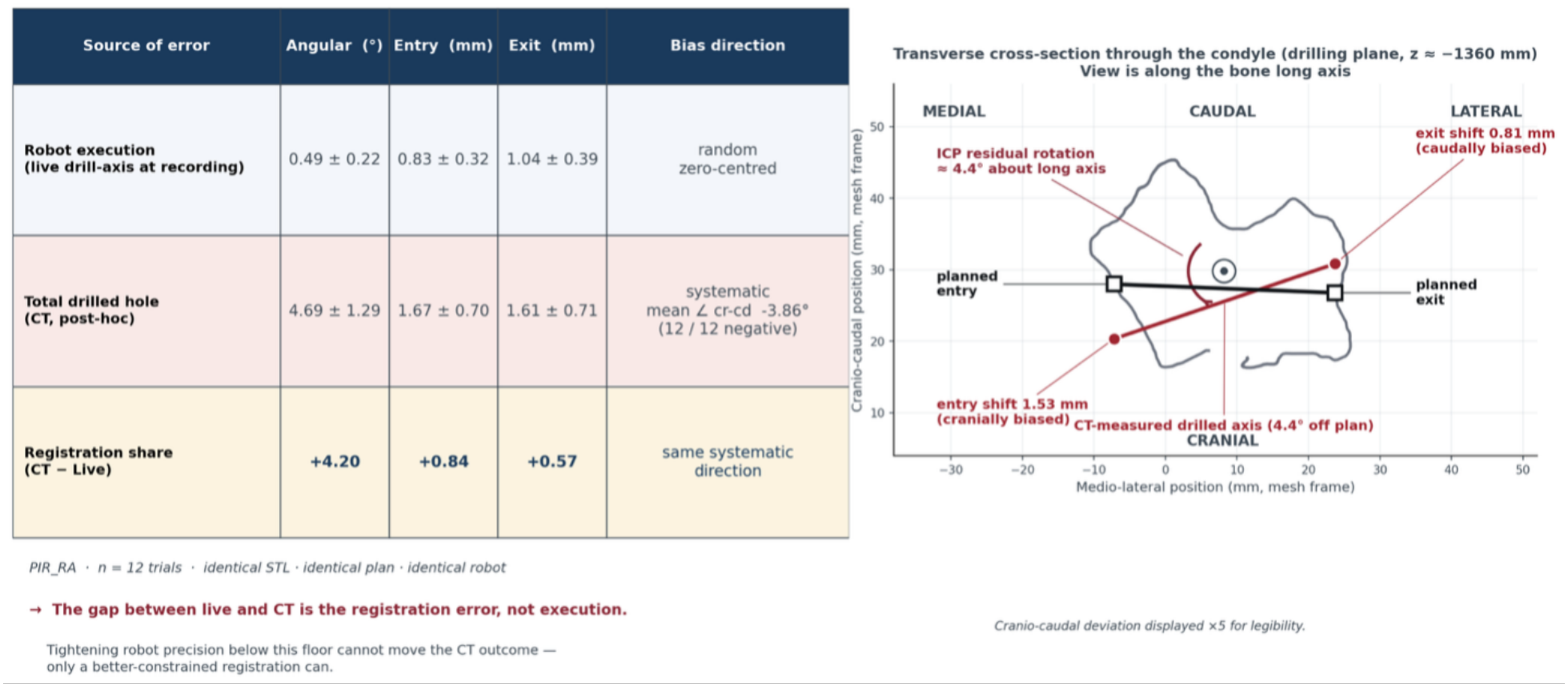
A comparison of VADAR measured and CT measured RA execution errors

In this study we have demonstrated equivalent registration accuracy with PIR and DIR methodologies. The use of robotic assistance (RA) improves repeatability for an individual surgeon, even if registration accuracy remains poor. Finally, registration accuracy rather than execution error remains the primary target for improving RA surgery for use in clinical practice. How clinically meaningful these improvements could be is unknown. A generic cylindrical model of the humeral condyle is shown in Figure 9 where we can see that clinically relevant entry offsets still leave wide safe trajectories for screw placement, all of which exceed the angular inaccuracies of either registration method.

**Figure 9.**
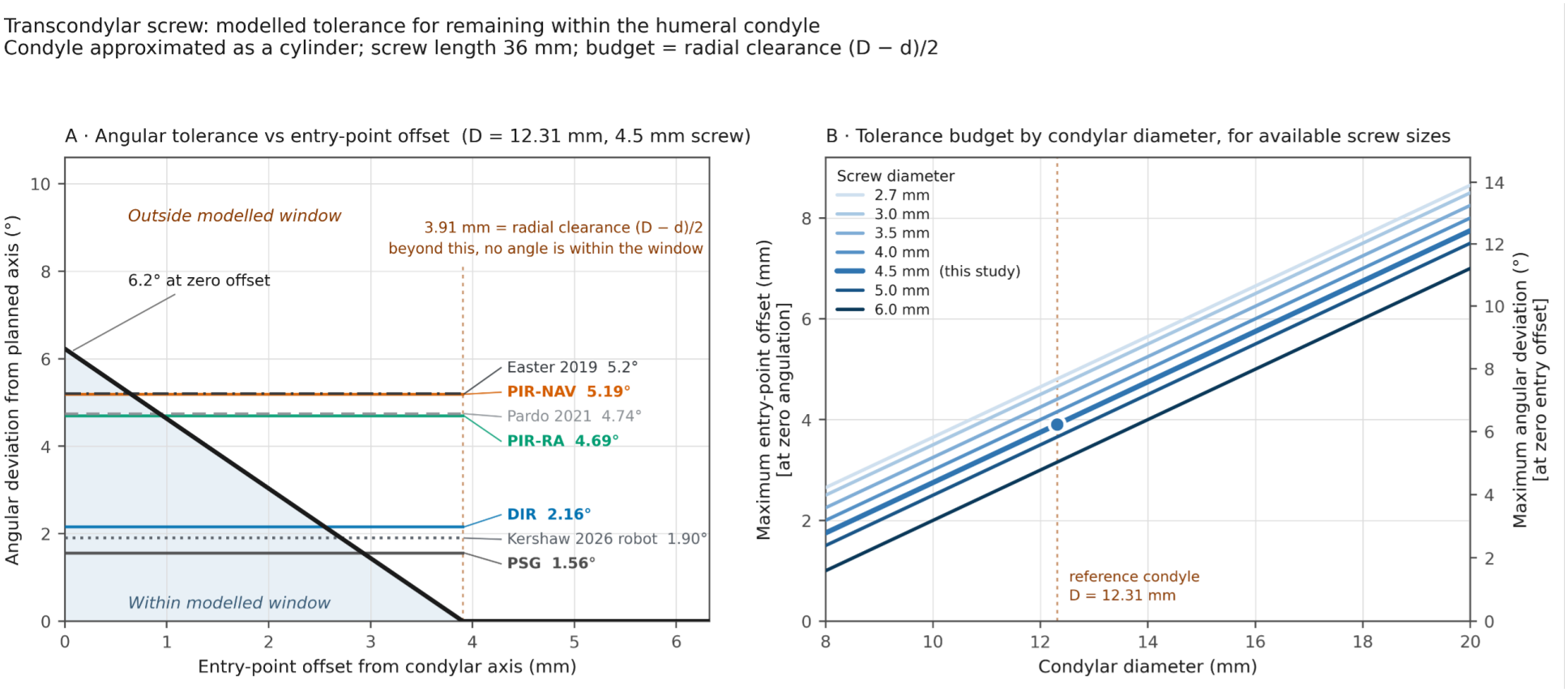
Modelling of tolerance for a transcondylar screw (diameter = d) within the humeral condyle. The condyle is approximated as a cylinder (diameter = D at the isthmus, medial to lateral length 36 mm; tolerance = radial clearance (D − d)/2). (A) Maximum angular deviation against entry-point offset for a 4.5-mm screw in a 12.31 mm condyle, an average size for a dog presenting with HIF, with mean angulation for each study group (bold) and three published techniques ^8,10,30^. (B) Tolerance across condylar diameters for available screw sizes, as maximum entry-point offset or equivalent angulation assuming corridor length = 36mm.

Whilst this model makes serious assumptions of the condyle as a perfect cylinder, for this idealised dog it estimates a 3.5° safety window for mean error in DIR and PIR navigations in the direction of entry point translation. This dog is not representative of the bone used in our study. This affords surgeons undertaking TCS placement a relatively wide entry placement position accuracy, albeit with a continued need for tight control over drill hole trajectory angulation. Previous work on the pelvis has shown experienced surgeons have a variance of approximately 4° when drilling perpendicular to a surface ^27^. This is likely greater on a slope such as the medial epicondyle. Technologies such as DIR provide visual feedback to limit this error, however robotic control provides active constraint to this trajectory variance.

The use of a PIR-based system with robotic assistance, rather than a DIR-based system with freehand drilling, offers a number of advantages. It does not require the time and expense of an intraoperative CT scan; in this study it had equivalent set up times and faster drilling times. The purchase cost of the VADAR and DelphiVet systems are both £35,000. Whilst a DIR-RA system would potentially reduce registration mediated variance, it is possible this would not provide any further clinical benefit or improve patient safety, whilst it would contribute to additional operative costs and time compared to a PIR approach in the humeral condyle.

Point based methods such as the MAKO systems (Stryker, Portage, Michigan) are widely used in human total hip and knee replacement ^28^. However, this approach may not be appropriate for all applications. As stated, the accuracy of PIR-based registration is highly dependent on the distribution of the point cloud used for ICP or point-to-point registration. A larger cloud with more balanced spread of points will yield a better registration. For procedures such as stabilization of sacro-iliac luxations, where minimally invasive exposure is preferred and accurate alignment of two bone structures is required, PIR accuracy may not be suitable and DIR may be more applicable ^15,16^. DIR studies performed to date have failed to achieve equivalence to the use of fluoroscopy, although this may represent surgeon learning curve with these new techniques. One recent study ^29^, showed the use of a telerobotic mechanism and fluoroscopy to align a drill guide for SI fixation. With incorporation of a semi-active robotic assistance to limit patient radiation exposures, this approach could show promise as a cost-reasonable solution in cases where registration would be challenging.

This study was performed by a single non-board certified operator using 3D-printed bone models; both characteristics limit external validity but are appropriate for a parametric development-pathway comparison in which understanding the engineering error budget takes priority over clinical generalizability. The PSG learning curve recovered here, a previously unreported negative Spearman correlation between drilling order and all three primary metrics, is a confounding factor that future PSG studies should prospectively control. Model material differed between arms (wood-PLA for PIR-Nav/PIR-Robot versus CABIOMEDE resin for PSG, DIR and PIR-Robot-Rep) and this could have introduced unquantified surface-stiffness and shape differences. With n = 12 specimens per arm the study is underpowered for formal superiority claims; sample size calculations for a powered cadaveric study should use the bootstrap SDs and variance ratios reported here. Cadaveric translation, with live soft tissue, real bone micro-architecture and the smaller exposures planned for the stab-based PIR workflow are essential next steps in determining clinical applicability.

## CONCLUSION

Five image-guided modalities for TCS placement were compared in 3D-printed humeral condyle models using an additive error-decomposition framework. All modalities cleared the binary clinical safety endpoint at the 4.5-mm screw diameter. The error-decomposition identified two anatomically anisotropic sources: registration-induced spread dominating the proximodistal axes (attributable to the distal-leaning ICP point cloud) and surgeon/display-mediated execution variance dominating the craniocaudal axes (attributable to the absence of a haptic referent across the cranially facing slope). Robotic execution removed the execution variance but not the registration variance. The rate-limiting engineering target for PIR-class systems is therefore the registration step, specifically point-cloud density rebalancing, rather than further actuator refinement. Cadaveric validation under real soft-tissue conditions is the essential next step.

## Acknowledgements

The authors would like to thank Dr Paddy Mannion for the provision of CT scans for this study, and Mateusz Pawlick (CABIOMEDE VET) for production of 3D printed models used. The authors would also like to note the foundational work by Dr Daniel Larby and Professor Fulvio Forni in the initial VADAR system, and the contributions of Dr Eva Rossi (Imaginalis) for her work on the DelphiVet navigation platform.

